# RSPO2 and RSPO3 differ from SFRP1 in promoting hypertrophic maturation through canonical WNT signalling during MSC chondrogenesis

**DOI:** 10.64898/2026.12.08.772161

**Authors:** Helen F Dietmar, Carina Binder, Safak Chasan, Kendra Jones, Valentina Trivigno, Tilman Walker, Christof Niehrs, Svitlana Melnik, Solvig Diederichs

## Abstract

**Background:** Mesenchymal stromal cells (MSCs) are an attractive cell source for cartilage regeneration. However, in vitro chondrogenesis drives MSCs toward a mature hypertrophic state resembling growth plate and osteoarthritic chondrocytes, rather than the stable phenotype of articular chondrocytes. Although WNT activity has been identified as one driving factor of hypertrophic maturation during MSC chondrogenesis, the responsible ligand(s) remain elusive. We previously observed that the expression of the WNT and BMP modulators RSPO2, RSPO3 and SFRP1 differed significantly between stable articular chondrocytes and MSC-derived hypertrophic chondrocytes; thus, we hypothesised that in addition to endogenous WNT ligands, these extracellular WNT modulators can regulate maturation during MSC chondrogenesis.

**Methods:** Human MSCs were subjected to standard chondrogenesis in the presence of TGF-β1 (10 ng/mL) and recombinant RSPO2, RSPO3 or SFRP1 (all 100 ng/mL) for up to 35 days. The archetypal canonical WNT ligand WNT3A (75 ng/mL) and the canonical WNT inhibitor DKK1 (200 ng/mL) were included as controls. Endogenous RSPO2 was silenced using siRNA.

**Results:** Over 5 weeks, all groups underwent robust chondrogenesis. RSPO2/3 significantly elevated expression and activity of the matrix mineralising enzyme ALP on day 35, and stimulated the expression of the hypertrophy/osteogenesis markers *IHH*, *ALPL* and *IBSP* on day 18, overall promoting chondrocyte maturation. In contrast, SFRP1 had no overall impact on chondrocyte maturation. Although solid-phase binding assays revealed a direct interaction between RSPO2/3 and SFRP1, SFRP1 modulated RSPO3-induced effects only slightly. Importantly, siRNA-knockdown of endogenous RSPO2 decreased ALP activity on day 14, confirming its functional role. Unaltered SMAD1/5/9 activation and stable *ID1* expression across interventions indicated that BMP pathway modulation did not account for the observed effects. In contrast, DKK1 abolished RSPO2-mediated ALP stimulation, consistent with a canonical WNT amplifying mechanism.

**Conclusion:** By amplifying canonical WNT signalling, RSPO2/3 promote chondrocyte maturation. Their BMP modulatory activity neither drives nor constrains this effect during MSC chondrogenesis. In contrast, SFRP1 had minor effects. Thus, endogenous RSPO2/3 can enable strong canonical WNT signalling despite low levels of WNT ligands, which can explain the difficulty in identifying the WNT ligand(s) driving chondrocyte maturation in this system.

## BACKGROUND

Adult articular cartilage has an extremely limited intrinsic regenerative capacity. Therefore, untreated focal cartilage defects increase the risk for degenerative joint diseases, such as osteoarthritis (OA). The current treatment gold-standard, autologous chondrocyte implantation (ACI), relies on the creation of a secondary cartilage defect in a non-load bearing area to harvest chondrocytes for subsequent expansion and implantation. Mesenchymal stromal cells (MSCs) are a type of adult stem cell that could serve as an alternative cell source for cartilage regeneration: They can be isolated from the bone marrow, thus eliminating the need for a second joint surgery, and are capable of differentiating into various mesenchymal cell lineages (1, 2). Under stimulation with the major chondro-inducer transforming growth factor beta (TGF-β), MSCs differentiate into chondrocytes *in vitro* and deposit an extracellular matrix (ECM) rich in type II collagen and proteoglycans, the two principal components of the hyaline cartilage ECM. Yet, in contrast to articular chondrocytes (AC), MSC-derived chondrocytes undergo hypertrophic differentiation under these conditions (3, 4). This hypertrophic phenotype, which also occurs in chondrocytes of the growth plate during endochondral bone formation, is prominently characterised by an upregulation of type X collagen, Indian hedgehog (*IHH*) and matrix-mineralising components, such as alkaline phosphatase (ALP/*ALPL*), and integrin binding bone sialoprotein (*IBSP*) (3–6). Notably, hypertrophy-like changes in chondrocyte phenotype also occur during OA (7, 8). Whereas the stable chondral phenotype of ACs persists even upon subcutaneous transplantation into mice, the endochondral phenotype of MSC-derived chondrocytes results in cartilage calcification and ectopic bone formation *in vivo* (4), which is highly undesirable for cartilage regeneration. Whilst several treatments with potent antihypertrophic effects during in vitro MSC chondrogenesis have been described before (9–13), none of these treatments were able to produce a lineage shift from a hypertrophic phenotype towards a stable, articular-like phenotype in vitro, and therefore, the endochondral differentiation of MSCs currently remains a barrier to their translational application for cartilage regeneration.

One pathway of interest in this context is WNT/β-catenin signalling. In the “off-state”, β-catenin is phosphorylated and thereby targeted for proteasomal degradation (reviewed in (14)). Binding of a WNT ligand to Frizzled (FZD) and low-density lipoprotein receptor-related protein 5/6 (LRP5/6) receptors results in their phosphorylation and eventually the inhibition of GSK3, allowing β-catenin accumulation, translocation to the nucleus, and activation of target gene transcription. Inhibition of WNT ligand secretion or applying the natural inhibitor of canonical WNT signalling dickkopf-1 (DKK1) (15–17) during MSC chondrogenesis strongly reduced chondrocyte hypertrophy (11, 18, 19). Building on data from developmental studies, as well as our own previous work, it appears likely that it is WNT/β-catenin, rather than β-catenin-independent WNT signalling, which promotes hypertrophy during MSC chondrogenesis. Yet, the endogenous drivers of WNT/β-catenin activity during MSC chondrogenesis remain largely unknown. Neither WNT3A, a well characterised WNT ligand to induce WNT/β-catenin signalling (20), nor any other canonical WNT ligand has been detected on protein level during MSC chondrogenesis. Thus, the responsible ligand(s) for the apparent WNT/β-catenin activity during MSC chondrogenesis remain to be identified. Our previous research on MSC chondrogenesis has led us to the assumption that the concentration of WNT/β-catenin-activating ligands may be below current limits of protein detection (11, 19).

Interestingly, a number of other proteins have been described to modulate WNT/β-catenin signalling, including *secreted Frizzled-related proteins* (SFRP1-5) and R-spondins (RSPO1-4). In our previous study, we already described differential expression of *SFRP1* and *RSPO2/3* between MSC-derived hypertrophic chondrocytes and non-hypertrophic ACs (11). All SFRPs have significant similarity to the extracellular domain of the WNT receptor Frizzled (FZD), and have generally been assumed to act as decoy receptors, binding and thereby inhibiting WNT ligands (21). Yet, reports demonstrated that SFRPs can enhance WNT diffusion and therefore also positively modulate WNT signalling (22–24). Whether SFRPs act as inhibitors or enhancers of WNT signalling thus appears to be context-dependent. Genetic ablation of *Sfrp1* in mice reportedly lead to a high bone mass phenotype as well as a shorter and more calcified hypertrophic zone of the growth plate (25), suggesting antihypertrophic properties of SFRP1 in cartilage. Additionally, in the spontaneous OA STR/ort mouse model, the *Sfrp1* gene was found to be the most affected gene in relation to OA onset by fine mapping of a quantitative trait locus (26), and transcriptomic studies indicated elevated expression of SFRP1 in the cartilage of a subset of knee OA patients (27). Together, these studies indicate that SFRP1 could be involved in promoting a stable chondrocyte phenotype. In contrast, RSPOs are WNT signalling agonists that synergise with WNT ligands and FZD, but have no apparent effect in gain-of-function experiments when acting alone (28). They have been described to stabilise FZD proteins on the cell surface, thereby amplifying WNT signalling in a WNT ligand-dependent manner (29). In line with an amplification of WNT activity, ectopic application of RSPO2 resulted in increased hypertrophic differentiation and cartilage degradation in a murine OA model (30, 31), and elevated *RSPO2* expression was also reported in osteoarthritic human cartilage (27, 32). Since inhibition of RSPO2 with a specific antibody was reported to reduce cartilage degradation in a murine OA model, RSPO2 has been proposed as a therapeutic target for OA modulation (31).

Whether SFRP1 and RSPO2/3 also affect chondrocyte hypertrophy and maturation during MSC chondrogenesis has not yet been investigated, but a detailed understanding of WNT-associated factors and how they contribute to chondrocyte hypertrophy is necessary to advance the clinical application of MSCs for cartilage defect regeneration. This could also lead to new insights into regulation of chondrocyte hypertrophy during cartilage-bone specification, with implications for OA progression. Thus, the aim of our study was to determine whether RSPO2/3 and/or SFRP1 regulate a hypertrophic phenotype during MSC chondrogenesis.

We subjected human bone marrow-derived MSCs to chondrogenesis in the presence of recombinant human RSPO2/3, DKK1, SFRP1, and/or WNT3A and analysed ECM deposition by staining for glycosaminoglycans and type II collagen, evaluated matrix mineralisation activity by ALP activity assay and examined gene expression of chondrocyte, hypertrophy and osteogenesis markers by qRT-PCR. We also analysed gene expression levels following siRNA-mediated *RSPO2* knockdown.

## MATERIALS AND METHODS

### Isolation and Expansion of MSCs

All procedures complied with the ethical standards of the ethics committee on human experimentation of the Medical Faculty of Heidelberg University (S-058/2020) and with the Helsinki Declaration of 1975 in its latest version. Human bone marrow aspirates were obtained with informed written consent from 17 female and 10 male patients (28-83 years old, mean age 59.9 years) undergoing total hip replacement, and MSCs were isolated as described before (2). In brief, aspirates were subjected to Ficoll-Paque Plus (Cytiva, Sweden) density gradient centrifugation and expanded in DMEM high glucose, 12.5 % FBS, 2 mM L-glutamine, 1 % non-essential amino acids (all Gibco, Life Technologies, Germany), 1 % penicillin/streptomycin (Biochrom, Germany), 0.1 % β-mercaptoethanol (Gibco, Life Technologies), 4 ng/mL human recombinant basic fibroblast growth factor-2 (FGF-2, Miltenyi Biotec, Germany).

### MSC chondrogenesis

Chondrogenic differentiation was performed in standard 3D pellet culture by pelleting 5 x 10^5^ cells/pellet in chondrogenic induction medium (DMEM high-glucose; Gibco, Life Technologies), 0.1 µM dexamethasone, 0.17 mM ascorbic acid-2 phosphate, 1 mM sodium pyruvate, 0.35 mM proline, (all from Sigma Aldrich, Germany), 1 % penicillin/streptomycin (Biochrom), 1 % ITS C premix (Corning, Germany), 10 ng/mL recombinant human TGF-β1 (Peprotech, Germany) for up to 5 weeks at 37°C, 6 % CO_2_ with medium changes three times a week. Where indicated, pellets were treated with 75 ng/mL WNT3A, 200 ng/mL DKK1 (both R&D Systems, Germany), or 100 ng/mL RSPO1, RSPO2, RSPO3 or SFRP1 (all Peprotech).

### Quantification of glycosaminoglycan and DNA content

One pellet per donor, time point, and condition was digested using 0.1 mg/mL proteinase K (ThermoFisher, Germany) in 50 mM Tris Hydrochloride (Carl Roth, Germany) containing 1 mM CaCl_2_ (Sigma) overnight at 60°C with shaking. Samples were diluted in Tris/EDTA buffer (Invitrogen, ThermoFisher) and mixed with 1,9-dimethylmethylene blue (DMMB) solution (48 µM, ThermoFisher, in 40 mM NaCl, 40 mM glycine, both Carl Roth). Absorbance was measured at 530 nm and GAG content calculated using a chondroitin 6-sulfate standard. The Quant-iT™-PicoGreen® kit (Invitrogen) was used according to the manufacturer’s instructions to quantify DNA content in proteinase K-digested samples, and DNA content calculated using a λ-DNA-derived standard curve.

### Quantitative reverse transcription PCR

Two to three pellets per donor, time point, and condition were pooled, mechanically minced and subjected to guanidinium isothiocyanate/phenol extraction (Trizol, Life Technologies, Germany). cDNA was reverse transcribed either from total RNA (d18 experiments) or from mRNA (d35), isolated using oligo(dT)-coupled magnetic beads (Dynabeads, Life Technologies, Germany). The Omniscript® reverse transcriptase kit (Qiagen, Germany), and oligo(dT) primers were used to reverse transcribe (m)RNA into cDNA. Transcript levels were determined by quantitative real time PCR using Light Cycler™ technology (Roche Diagnostics, Germany) and specific primer pairs (table 1). Gene expression levels were calculated relative to the mean expression of the reference genes *CPSF6* and *RPL13* using the ΔCt method. For chondrocyte maturation markers, such as *COL10A1*, *IHH*, *IBSP* and *ALPL*, expression was normalised to *COL2A1* expression as described previously (19).

**Table 1-.**
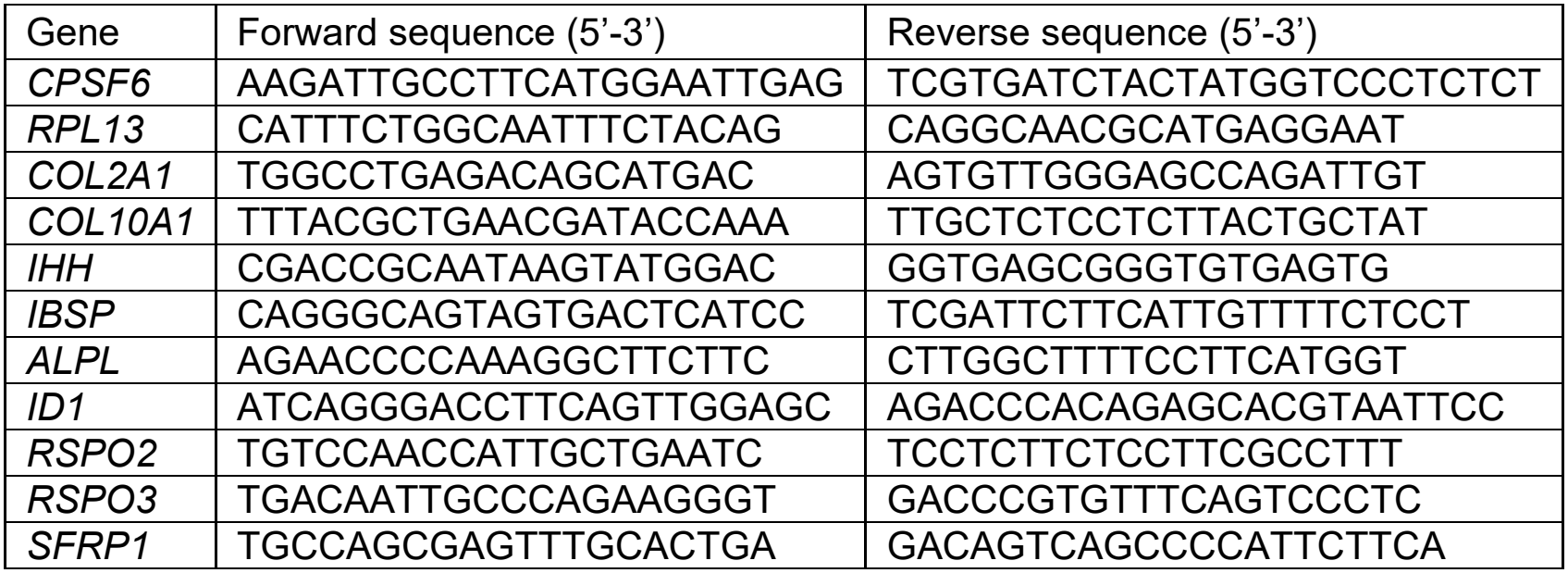
Primer sequences for qRT-PCR.

### ALP activity assay

Culture supernatants were pooled from three to six pellets per group. 100 μL supernatant was incubated with 100 μL substrate [10 mg/mL p-nitrophenyl phosphate (Sigma Aldrich, Germany) in 0.1 M Glycin (Carl Roth), 1 mM MgCl_2_ (Sigma Aldrich), 1 mM ZnCl_2_ (Sigma Aldrich), pH 9.6]. Absorbance was then measured at 405/490 nm (FLUOstar Omega, BMG LABTECH) and ALP activity (ng/mL/min) calculated using a standard curve made from p-nitrophenol (Sigma Aldrich).

### Histology

Pellets were fixed for 2 h in 4 % paraformaldehyde (Merck, Germany), followed by dehydration and wax embedding. 5 μm paraffin sections were stained according to standard histological procedures with safranin O (0.2 % Safranin O (Fluka, Sigma Aldrich) in 1 % acetic acid), and with Certistain Fast Green (Merck, 0.04 % in 0.2 % acetic acid) as counterstain. For immunohistochemistry, sections were treated with 4 mg/mL hyaluronidase followed by 1 mg/mL pronase (both Roche Diagnostics) for type II collagen immunostaining or 0.02 mg/mL proteinase XXIV (Sigma-Aldrich) for type X collagen, and unspecific binding sites were blocked with 5 % BSA (SigmaAldrich). Type II collagen was visualized using mouse anti-human type II collagen antibody (1:1000, clone II-4CII, 8631712, MP biomedicals, Santa Ana, CA, USA), type X collagen using mouse anti-human type X collagen antibody (1:100, clone X53, no. 41-9771-82, Invitrogen) followed by ALP-coupled anti-mouse secondary antibody (1-step goat anti mouse alkaline phosphatase, DPVO55AP, Immunologic, WellMed, MS Arnhem, Netherlands) and incubation with ImmPACT® Vector® Red Substrate (Vector Laboratories, Newark, CA, USA).

### siRNA-knockdown of RSPO2

ON-TARGETplus Non-targeting Control siRNA #1 (D-001810-01-0, Horizon Discovery, United Kingdom) and siGenome SMART Pool human RSPO2 siRNA (M-017888-01-0005, Horizon Discovery) were transfected using Dharmafect™ (Horizon Discovery) according to the manufacturer’s instructions. In brief, siRNAs were diluted to 50 nM in siRNA buffer, and mixed with Dharmafect™ transfection reagent diluted in FBS- and antibiotic-free DMEM media. After incubation for 30 min at room temperature, the transfection mix was added to the prepared cell suspension. After incubating for 5 min, chondrogenic media was added and cells were dispensed into Eppendorf tubes at 5 x 10^5^ cells. Chondrogenic media was changed 24 h after transfection, and MSC chondrogenesis carried out as described above.

### Topflash reporter assay

Topflash reporter assay was performed as described previously (33). In brief, HEK293T cells were plated at 20000 cells/well in a 96-well plate, and transfected with a total of 75 ng DNA containing 5 ng Firefly luciferase (Topflash) and 1 ng Renilla luciferase plasmids using XtremeGene transfection reagent (Roche Diagnostics). After 24 h, medium was replaced with control or WNT3A-conditioned medium and/or recombinant RSPO2, RSPO3 and SFRP1. Control and WNT3A-conditioned media were derived from L-cells as described before (33). Luciferase detection was performed using Dual Luciferase Assay Kit (E1910, Promega, Madison, WI, USA) according to the manufacturer’s instructions.

### Preparation of protein lysates, SDS-PAGE and western blotting

MSCs were treated with 300 ng/mL RSPO2/3 in chondrogenic media for 23 h, before 10 ng/mL TGF-β1 (Peprotech) or 10 ng/mL BMP4 (R&D Systems) were added for 1 h. Following collection, samples were vortexed in PhosphoSafe extraction reagent (Merck) to facilitate cell lysis, before centrifuging at 4°C for 20 min. Cleared lysates were mixed with 4x Laemmli loading buffer and boiled at 95°C for 5 min before being subjected to standard SDS-PAGE. Proteins were then transferred onto a nitrocellulose membrane (Amersham™, GE Healthcare, Chalfont St Giles, UK). Membranes were blocked in 5 % skimmed milk in TBS-T, before being probed with primary antibody against phosphorylated SMAD1/5/9 (1:250, Ser463/465, Ser465/467, #13820, Cell Signaling Technology, Danvers, MA, USA) or β-actin (1:10000, GTX26276, GeneTex, Irvine, CA, USA) at 4°C overnight. Detection was carried out using horseradish peroxidase-conjugated secondary antibodies (goat anti rabbit IgG 1:10000, 111-035-046, Jackson ImmunoResearch and goat anti mouse IgG 1:5000, 111-035-071, Jackson ImmunoResearch, Ely, UK) and enhanced chemiluminescence (Roche Diagnostics, Germany/Advansta, USA). Following detection of pSMAD1/5/9, membranes were re-incubated in total SMAD1/5 antibody mix (ab33902, 1:500, ab40771, 1:1000, abcam, Cambridge, UK) overnight and detection carried out as described above.

### Solid phase binding assay

Recombinant RSPO2, RSPO3, SFRP1 (all Peprotech) or 5% BSA/TBS-T (as background control) were coated onto 96-well plates overnight at 4°C, before wells were blocked with 5 % BSA/TBS-T for 1 h to prevent unspecific binding. For recombinant SFRP1 coated plates, serial dilutions of conditioned media containing alkaline phosphatase (ALP)-tagged RSPO2 or ALP-RSPO3 (34, 35) were prepared, added and incubated overnight at 4°C. ALP-tagged SFRP1 was produced by digesting the pcDNA3-deltaC-RSPO3-ALP construct (34, 35) with EcoRI and BglII, excising the *RSPO3* sequence, followed by ligating the cDNA sequence encoding SFRP1 into the vector backbone. HEK293T cells were transfected with the plasmid for conditioned media production. For RSPO2/3 coated plates, serial dilutions of conditioned media containing ALP-tagged SFRP1 were prepared, added and incubated overnight at 4°C. Bound ALP-tagged ligand was detected using AquaSpark™ Alkaline Phosphatase Substrate (Serva Electrophoresis, Germany) by recording Firefly luciferase luminescence, and background signals from BSA-coated wells subtracted for analysis.

### Statistical analysis

Data were analysed using SPSS Statistics (Version 29.0.0.0, IBM, Armonk, NY, USA). Box plots show interquartile range (IQR) extending between the 25^th^ and 75^th^ percentiles, lines represent median values and whiskers extend to minimum and maximum values. Dots represent different bone marrow donors. Mann-Whitney-U tests were applied to compare control and individual treatments, paired student’s t-tests were used for the analysis of *RSPO2*, *RSPO3*, *SFRP1* and *COL2A1* expression over time during MSC chondrogenesis. Results were considered statistically significant at p≤0.05.

### Exploration of publicly available RNAseq data using SkeletalVis

Publicly available RNAseq data of human MSCs undergoing chondrogenesis (36) (GSE109503) were explored using SkeletalVis (37) and log_2_ fold changes with adjusted p-values extracted.

## RESULTS

### Expression of endogenous RSPO2, RSPO3 and SFRP1 during MSC chondrogenesis

Having previously identified differential expression of *RSPO2*, *RSPO3* and *SFRP1* on day (d) 28 of (re-)differentiation of non-hypertrophic hACs and hypertrophic MSC-derived chondrocytes (11), we now assessed expression of *RSPO2*, *RSPO3* and *SFRP1* over the course of MSC chondrogenesis. Whilst *RSPO2* expression increased in the initial stages of MSC chondrogenesis (Fig. 1A), which is in agreement with publicly available data (36) (Suppl. table 1), *RSPO3* expression remained fairly constant throughout the culture period (Fig. 1B). Interestingly, *SFRP1* expression declined from d0 to d21 (Fig. 1C), also consistent with a publicly available dataset (Suppl. table 1). In order to investigate their effects on chondrocyte maturation during MSC chondrogenesis, we then subjected MSCs to standard chondrogenic pellet culture and applied recombinant RSPO2 or RSPO3 throughout the 35 day-culture period. The concentration of RSPO2/3 (100 ng/mL) was selected based on the ability of RSPO2 and RSPO3 to enhance WNT3A-induced Topflash reporter activity (Fig. S1A). Of note, recombinant SFRP1 did not alter WNT3A-induced Topflash reporter activity (Fig. S1A).

**Figure 1-.**
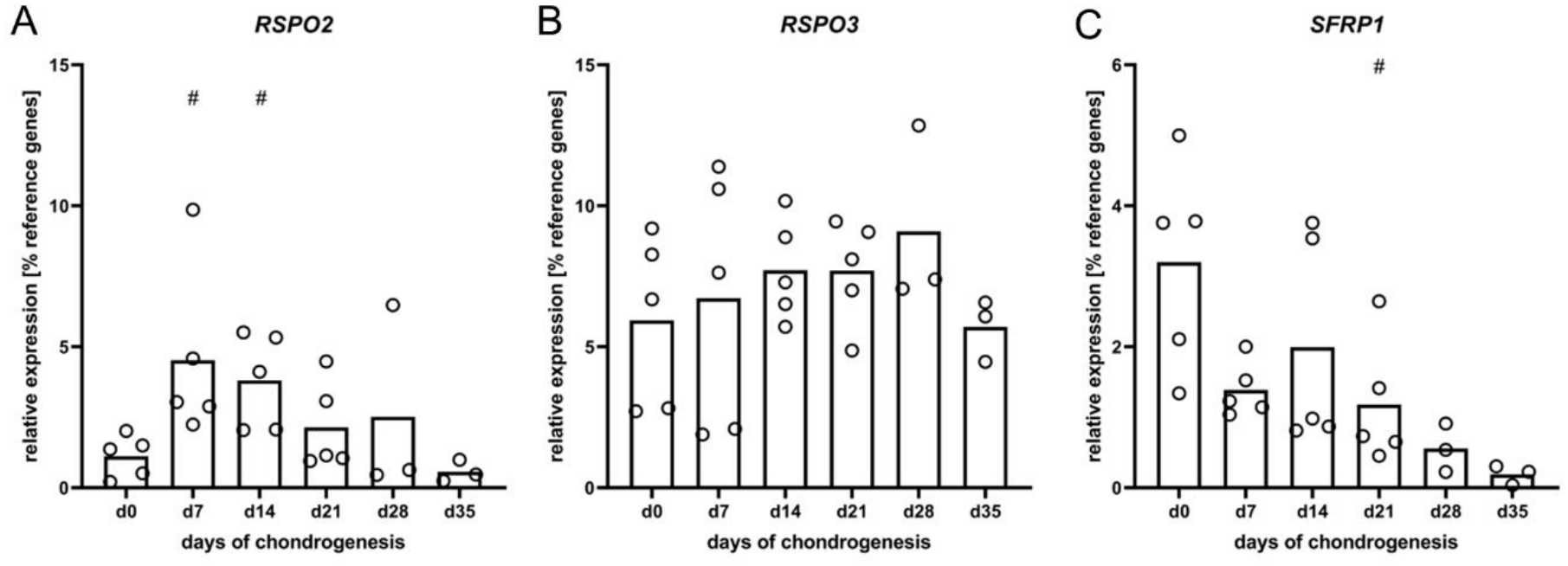
Gene expression of extracellular WNT modifiers *RSPO2*, *RSPO3* and *SFRP1* during MSC chondrogenesis. Chondrogenic differentiation of MSCs was carried out in standard 3D pellet culture in the presence of TGF-β1 for the indicated number of days and samples collected for RNA isolation in weekly intervals. Gene expression analysis by qRT-PCR was performed using specific primers for (A) *RSPO2,* (B) *RSPO3*, and (C) *SFRP1*. *RPL13* and *CPSF6* were used as reference genes. Bars indicate mean expression, # indicates p<0.05 vs d0. *P*-values were calculated using paired student’s t-test.

### Presence of recombinant RSPO2/3 is permissive of MSC chondrogenesis

At the end of MSC chondrogenesis (d35) in presence or absence of RSPO2/RSPO3, we analysed proteoglycan distribution histologically by Safranin-O staining, and type II collagen deposition by immunohistochemistry, and quantified the amount of sulphated glycosaminoglycans (GAGs) by dimethylmethylene blue (DMMB) assay. In addition, we examined *COL2A1* gene expression. There were no significant differences in ECM deposition and distribution between untreated and RSPO3-treated pellets (Fig. 2A, B) and *COL2A1* expression levels were increased from d0 to d35 under both conditions (Fig. 2C). No striking differences in ECM deposition by addition of RSPO2 were observed by histology, although it appeared (*p* = 0.068) to have a slight effect on GAG accumulation as measured by DMMB assay (Fig. 2D, E); however, even in RSPO2-treated samples, GAG content exceeded 50 µg GAG/µg DNA, indicating robust chondrogenesis. RSPO2 treatment also did not impair the rise of *COL2A1* expression levels from d0 to d35 of MSC chondrogenesis (Fig. 2F). We therefore concluded that treatment with either RSPO2 or RSPO3 did not generally compromise MSC chondrogenesis, and next examined their effects on markers of chondrocyte hypertrophy and maturation.

**Figure 2-.**
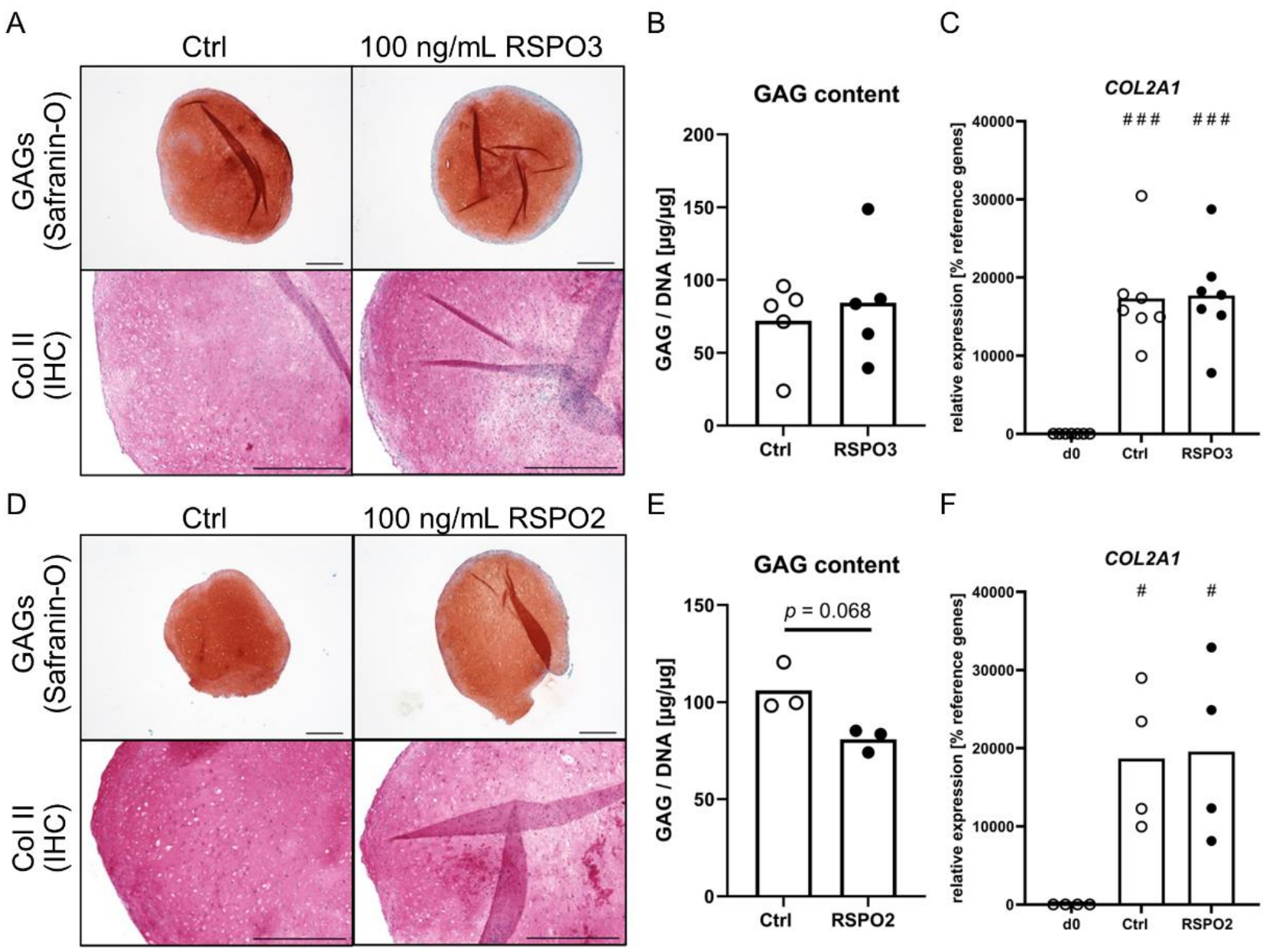
Robust MSC chondrogenesis in the presence of exogenous RSPO3/RSPO2. MSC pellets were cultured in chondrogenic differentiation medium containing TGF-β1 for 35 days with or without addition of 100 ng/mL RSPO3 (A-C) or RSPO2 (D-F) throughout the culture period. (A, D) Histological staining of glycosaminoglycans (GAGs) by safranin-O/fast green staining and of type II collagen (Col II) by immunohistochemistry. N = 7 (RSPO3), 3 (RSPO2). Scale bar: 500 µm. (B, E) Quantification of GAG content by DMMB assay. GAG content was normalised to DNA content, as measured by PicoGreen assay. N = 5 (RSPO3), 3 (RSPO2). (C, F) Gene expression analysis of the chondrocyte marker *COL2A1* by qRT-PCR, using *RPL13* and *CPSF6* as reference genes. N = 7 (RSPO3), 4 (RSPO2). Bars indicate means, # indicates p<0.05, # # # indicate p<0.001 vs d0 as determined by paired student’s t-test.

### RSPO2/3 stimulate matrix-mineralising ALP activity via canonical WNT activity throughout MSC chondrogenesis

Expression of the hallmark chondrocyte hypertrophy marker, *COL10A1*, as well as type X collagen deposition were not affected by addition of RSPO3 (Fig. 3A, B). Although expression of both *IHH* and *IBSP* was increased in 5 out of 7 donors, this did not reach statistical significance; however, *ALPL* expression levels were significantly elevated on d35 of MSC chondrogenesis. Indeed, RSPO3 treatment resulted in significantly elevated ALP activity from d14 of chondrogenesis (Fig. 3C). Although RSPO2 treatment unexpectedly reduced *COL10A1* expression slightly (Fig. 3D), type X collagen deposition was comparable to controls (Fig. 3E). *ALPL* expression (Fig. 3D) and ALP activity throughout chondrogenesis were also increased when RSPO2 was added alone, but not in the presence of the canonical WNT antagonist DKK1, whereas DKK1 alone reduced ALP activity as expected (Fig. 3F, Fig. S1B). Addition of DKK1 also prevented upregulation of *ALPL* expression by RSPO3 and interfered with the RSPO3-mediated increase in ALP activity (Fig. S1C, D), verifying that RSPO2/3 act as canonical WNT ligand-dependent agonists also during MSC chondrogenesis.

**Figure 3-.**
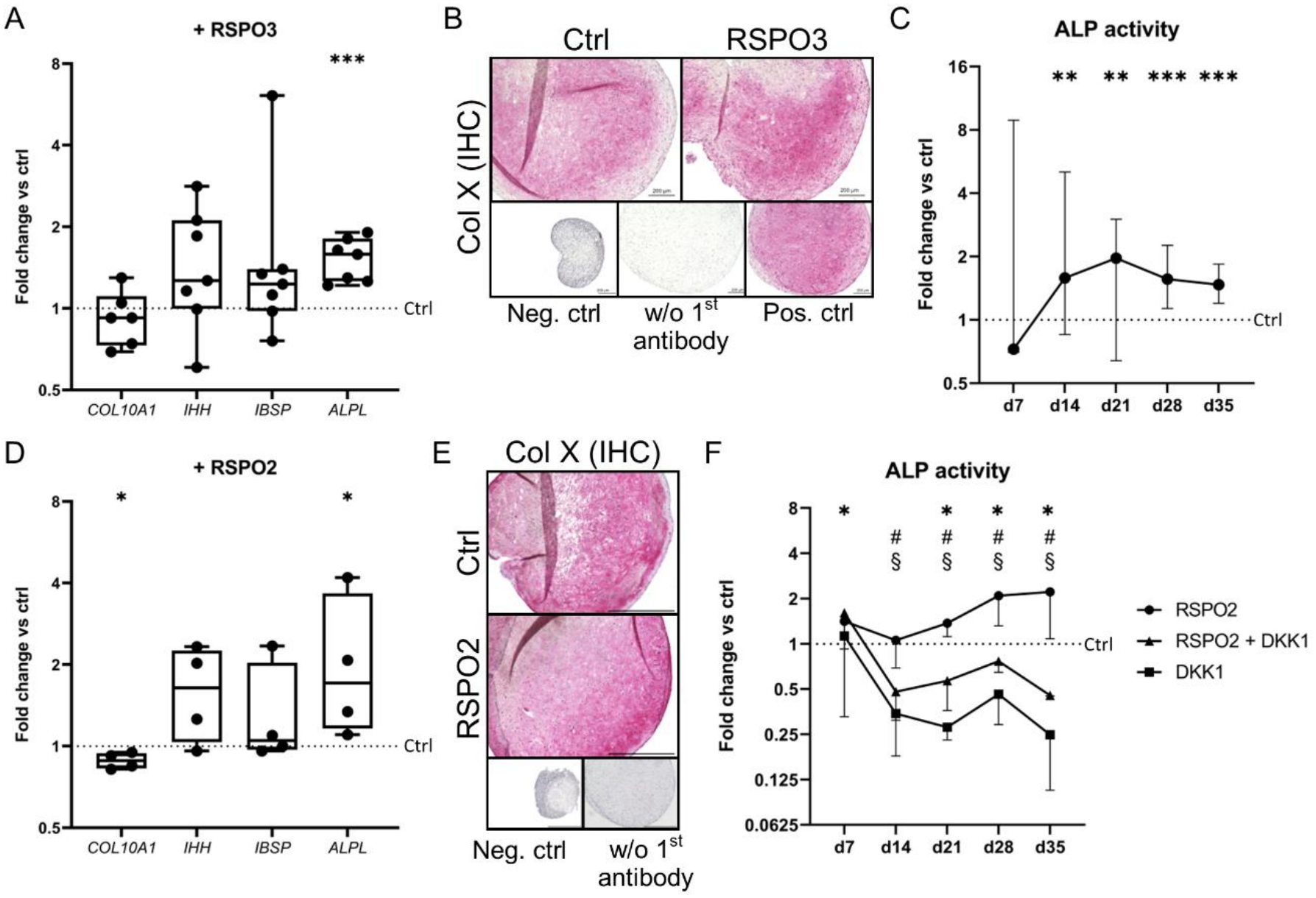
Exogenous RSPO3/RSPO2 increase matrix mineralising ALP activity during MSC chondrogenesis. MSC pellets were cultured in chondrogenic differentiation medium containing TGF-β1 for 35 days with or without addition of 100 ng/mL RSPO3/RSPO2 throughout the culture period. (A, D) Expression of chondrocyte hypertrophy markers (*COL10A1, IHH*) and markers of matrix mineralisation (*IBSP, ALPL*) was assessed by qRT-PCR, normalised to *COL2A1* expression, and fold changes calculated relative to the untreated control (dotted line). Box plots represent the interquartile range (25th – 75th percentile), lines within the box the median, and whiskers extend to the maximum and minimum value. *** indicate p<0.001 as determined by Mann-Whitney-U testing vs control set to 1 (dotted line). N = 6-7 (RSPO3), N = 4 (RSPO2). (B, E) Detection of type X collagen (Col X) by immunohistochemistry. N = 3 (RSPO3), 4 (RSPO2). Human articular chondrocytes cultured for 35 days in the presence of TGF-β1 served as negative control, previously stained MSC-derived chondrocytes as positive control. Scale bar: 500 µm unless otherwise indicated. (C) Conditioned media from untreated and RSPO3-treated pellets were collected at the indicated time points, ALP activity determined and fold changes calculated relative to the untreated control (dotted line). ** and *** indicate p<0.01 and p<0.001, respectively, as determined by Mann-Whitney-U testing (RSPO3 vs control). N = 3-7. Data shown as median + 95 %CI. (F) Conditioned media from non-treated, RSPO2-treated, RSPO2+DKK1 or DKK1-treated pellets were collected at the indicated time points, ALP activity determined and fold changes calculated relative to the untreated control (dotted line). N = 3. Data shown as median −95 %CI, * p<0.05 RSPO2 vs ctrl, # indicate p<0.05 RSPO2+DKK1 vs ctrl, § indicate p<0.05 DKK1 vs ctrl, respectively, as determined by Mann-Whitney-U testing.

### RSPO2/3 mimic effects of WNT3A on expression of chondrocyte maturation markers on d18 of MSC chondrogenesis with no obvious alterations in BMP signalling

Since RSPO2/3 treatment resulted in elevated ALP activity early on during MSC chondrogenesis, whilst other hypertrophic and osteogenic markers appeared largely unaffected, we next asked whether RSPO2/3 treatment may exert more transient effects at earlier stages of MSC chondrogenesis. During our recent study, we applied the archetypal canonical WNT ligand WNT3A in parallel with DKK1 from d14 of MSC chondrogenesis (19) and observed similar effects on hypertrophic and osteogenic markers at d18 and d28 of chondrogenesis. Thus, we treated MSC pellet cultures with RSPO2/RSPO3 from d14 of chondrogenesis, and analysed markers of chondrocyte maturation on d18, including treatment with WNT3A as a positive control (19). Both RSPO2 and RSPO3 have been reported to also act as BMP antagonists (34), whereas this is not the case for RSPO1. Thus, although we did not observe any obvious effects of RSPO2/3 on SMAD1/5/9 phosphorylation in MSCs (Fig. S2A) or *ID1* expression after 35 days of MSC chondrogenesis (Fig. S2B), we included RSPO1 treatments as an additional control in some experiments. Using this treatment regimen, we first examined *COL2A1* expression, which increased in all groups compared to d0 (Fig. S3A), confirming successful MSC chondrogenesis; however, WNT3A treatment resulted in slightly lower *COL2A1* expression levels when compared to the control (Fig. 4A). In contrast, *COL10A1* expression remained unaffected by all treatments (Fig. 4B) in line with our previous observations (11). At this earlier timepoint, treatment with RSPO3 significantly stimulated *IHH* expression, as did treatment with RSPO1 and WNT3A (Fig. 4C), indicating that stimulation of canonical WNT activity by RSPOs promotes *IHH* expression. Similarly, RSPO3 and WNT3A treatment significantly enhanced expression of the osteogenic markers *IBSP* (Fig. 4D), *ALPL* (Fig. 4E) and ALP activity (Fig. 4F). RSPO1 stimulated *IBSP* and *ALPL* expression in 3 out of 4 donors (Fig. 4D, E). Together, these data reveal that the canonical WNT agonist RSPO3 can stimulate expression of *IHH* and osteogenic markers *IBSP* and ALP during MSC chondrogenesis.

**Figure 4-.**
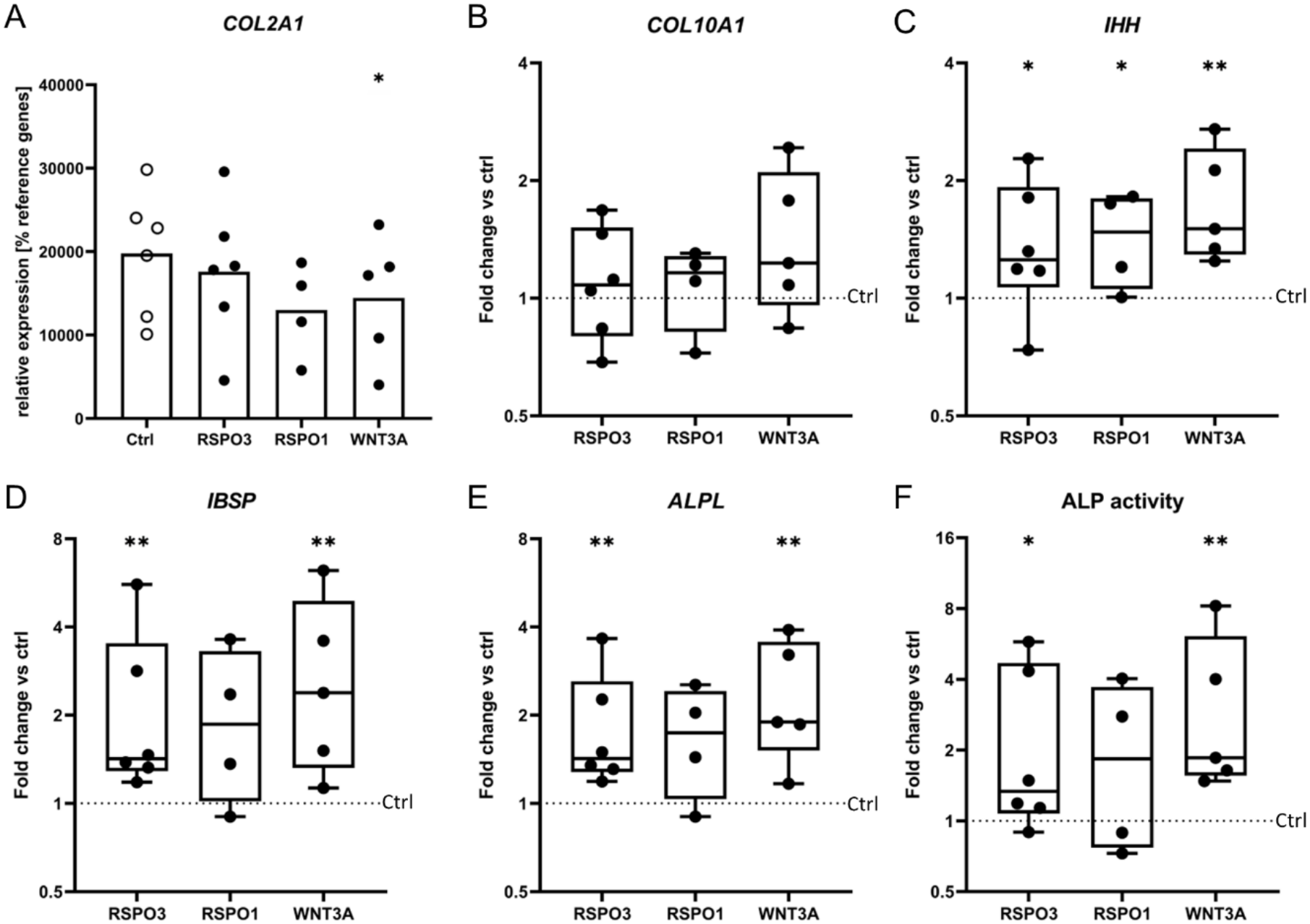
Exogenous RSPO3 enhances chondrocyte maturation markers at early stages of MSC chondrogenesis. MSC pellets were cultured in chondrogenic differentiation medium containing TGF-β1 for 18 days with or without addition of recombinant proteins from d14. (A) Gene expression analysis of the chondrocyte marker *COL2A1* by qRT-PCR, using *RPL13* and *CPSF6* as reference genes. * indicates p<0.05 as determined by paired student’s t-test. Expression of chondrocyte hypertrophy markers (B) *COL10A1*, (C) *IHH* and markers of matrix mineralisation (D) *IBSP*, (E) *ALPL* was assessed by qRT-PCR, normalised to *COL2A1* expression and fold changes calculated relative to the untreated control (dotted line). (F) ALP activity was measured in conditioned media and fold changes calculated relative to the untreated control (dotted line). Box plots represent the interquartile range (25^th^ – 75^th^ percentile), lines within the box the median, and whiskers extend to the maximum and minimum value. * and ** indicate p<0.05 and p<0.01, respectively, as determined by Mann-Whitney-U testing (treatment vs control). N = 4-6.

Similar trends were observed following RSPO2 treatment (Fig. 5A-D, Fig. S3B, C), including a significant upregulation of *IBSP* and expression of *IHH* and *ALPL* being enhanced in all but one donor. Next, we interrogated whether our findings also apply to endogenous RSPO2. Using siRNA, we knocked down endogenous RSPO2 during the initial 14 days of MSC chondrogenesis (Fig. 5E). Endogenous *RSPO2* expression was significantly reduced on d14 of chondrogenesis. *IBSP* expression was lower in 3 out of 4 donors on day 14 and ALP activity was significantly decreased by d14. Of note, *ID1* expression remained unchanged (Fig. S2C). Together, our data demonstrate that the canonical WNT agonists RSPO2/3 can promote chondrocyte maturation during MSC chondrogenesis.

**Figure 5-.**
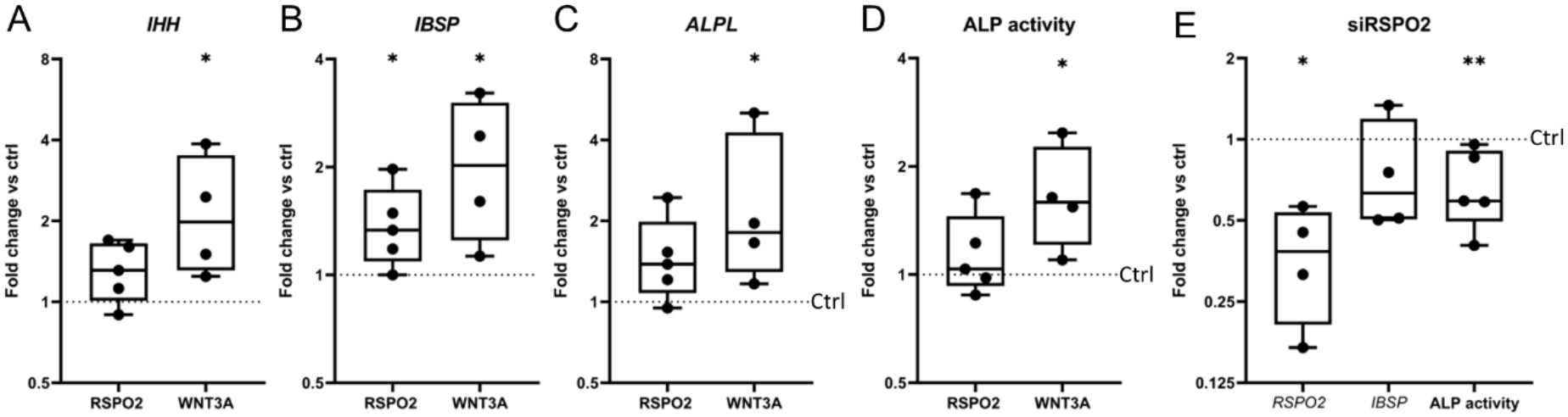
Influence of RSPO2 on chondrocyte maturation markers in early stages of MSC chondrogenesis. MSC pellets were cultured in chondrogenic differentiation medium containing TGF-β1 for 18 days with or without addition of recombinant proteins from d14. Expression of chondrocyte hypertrophy marker (B) *IHH* and markers of matrix mineralisation (B) *IBSP*, (C) *ALPL* was assessed by qRT-PCR, normalised to *COL2A1* expression, and fold changes calculated relative to the untreated control (dotted line). (D) ALP activity was measured in conditioned media and fold changes calculated relative to the untreated control (dotted line). N = 5 (RSPO2), 4 (WNT3A). (E) Endogenous RSPO2 was knocked down using siRNA and expression of *RSPO2*, *IBSP* and ALP activity determined as before, with fold changes calculated relative to the control treated with non-targeting siRNA (N=4). Box plots represent the interquartile range (25^th^ – 75^th^ percentile), lines within the box the median, and whiskers extend to the maximum and minimum value. * and ** indicate p<0.05 and p<0.01, respectively, as determined by Mann-Whitney-U testing vs control set to 1.

### SFRP1 does not affect canonical WNT activity-driven chondrocyte maturation during MSC chondrogenesis

In contrast to RSPO2/3, SFRP1 has been ascribed roles both as an enhancer or inhibitor of WNT activity. In order to decipher the contribution of SFRP1 to chondrocyte maturation during MSC chondrogenesis, we applied recombinant SFRP1 to MSC pellet cultures from d14 and examined markers of chondrocyte maturation on d18. Since we observed a direct interaction of SFRP1 and RSPO3 in solid-phase binding assays (Fig. S4A, B), we also included a co-treatment of SFRP1 and RSPO3, interrogating whether these WNT modifiers interact. Again, *COL2A1* expression levels remained unaffected by the different treatments (Fig. 6A, Fig. S3D). Surprisingly, SFRP1 slightly increased *COL10A1* expression, whereas co-treatment of SFRP1 and RSPO3 as well as RSPO3 alone did not consistently alter *COL10A1* expression (Fig. 6B). SFRP1 alone did not significantly change *IHH*, whereas RSPO3 increased *IHH* expression in 3 out of 4 donors, and the combination of RSPO3 and SFRP1 resulted in significantly elevated expression of *IHH* (Fig. 6C). SFRP1 alone did also not significantly alter *IBSP* and *ALPL* expression as well as ALP activity (Fig. 6D-F), whereas both RSPO3 alone and in combination with SFRP1 stimulated *IBSP* and *ALPL* expression as expected (Fig. 6D, E). ALP activity was also elevated by RSPO3 alone and in 3 out of 4 donors when RSPO3 and SFRP1 were applied together (Fig. 6F). These data indicate SFRP1 was not able to alter endogenous canonical WNT activity, and at least did not antagonise exogenous RSPO3 at this time point, and did not strongly alter chondrocyte maturation.

**Figure 6-.**
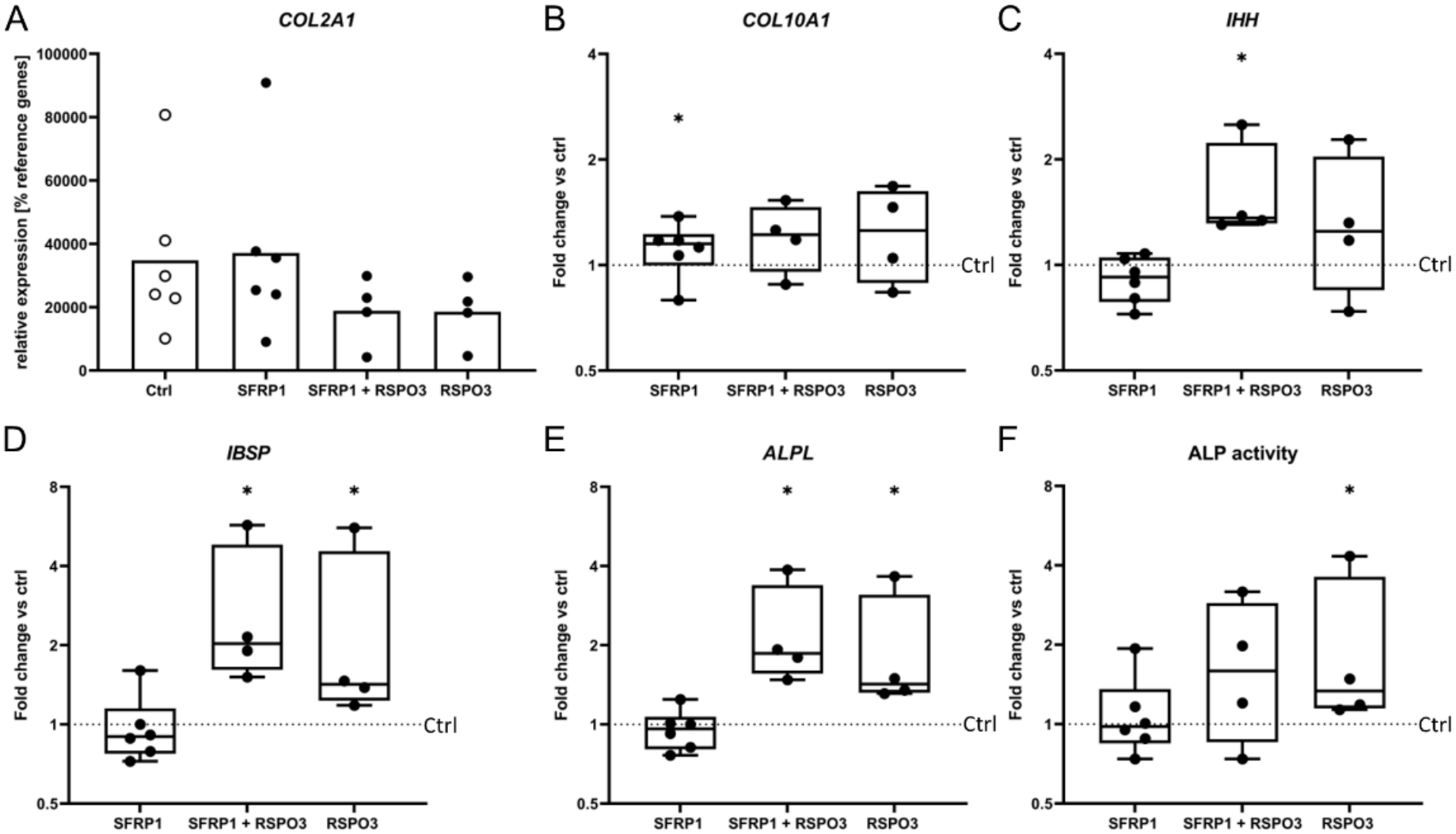
SFRP1 does not prominently alter chondrocyte maturation during the early stage of MSC chondrogenesis. MSC pellets were cultured in chondrogenic differentiation medium containing TGF-β1 for 18 days with or without addition of recombinant proteins from d14. (A) Gene expression analysis of the chondrocyte marker *COL2A1* by qRT-PCR, using *RPL13* and *CPSF6* as reference genes. Expression of chondrocyte hypertrophy markers (B) *COL10A1*, (C) *IHH* and markers of matrix mineralisation (D) *IBSP*, (E) *ALPL* was assessed by qRT-PCR, normalised to *COL2A1* expression and fold changes calculated relative to the untreated control (dotted line). (F) ALP activity was measured in conditioned media and fold changes calculated relative to the untreated control (dotted line). Box plots represent the interquartile range (25^th^ – 75^th^ percentile), lines within the box the median, and whiskers extend to the maximum and minimum value. * indicate p<0.05 as determined by Mann-Whitney-U testing vs control set to 1.

We also applied SFRP1 and/or RSPO3 from d0 to d35 of MSC chondrogenesis. In this case, co-treatment appeared to reduce GAG accumulation as measured by DMMB assay, whereas SFRP1 treatment alone did not affect GAG content or *COL2A1* expression (Fig. 7A-C). None of the treatments altered *COL10A1* expression (Fig. 7D). SFRP1 alone also did not affect *IHH*, *IBSP* and *ALPL* expression, but all were stimulated by co-treatment of RSPO3 and SFRP1, and at least in 3 out of 4 donors also by RSPO3 alone (Fig. 7E-G, Fig. S3E). Together, our data indicate that SFRP1 did not alter endogenous canonical WNT activity, or antagonise exogenous RSPO3 and did not change chondrocyte maturation during MSC chondrogenesis, even though the stimulatory effects of RSPO3 appeared slightly more consistent under co-treatment with SFRP1. We therefore did not test a co-treatment of SFRP1 and RSPO2, although we also observed some binding of SFRP1 to RSPO2 in solid-phase binding assays (Fig. S4C).

**Figure 7-.**
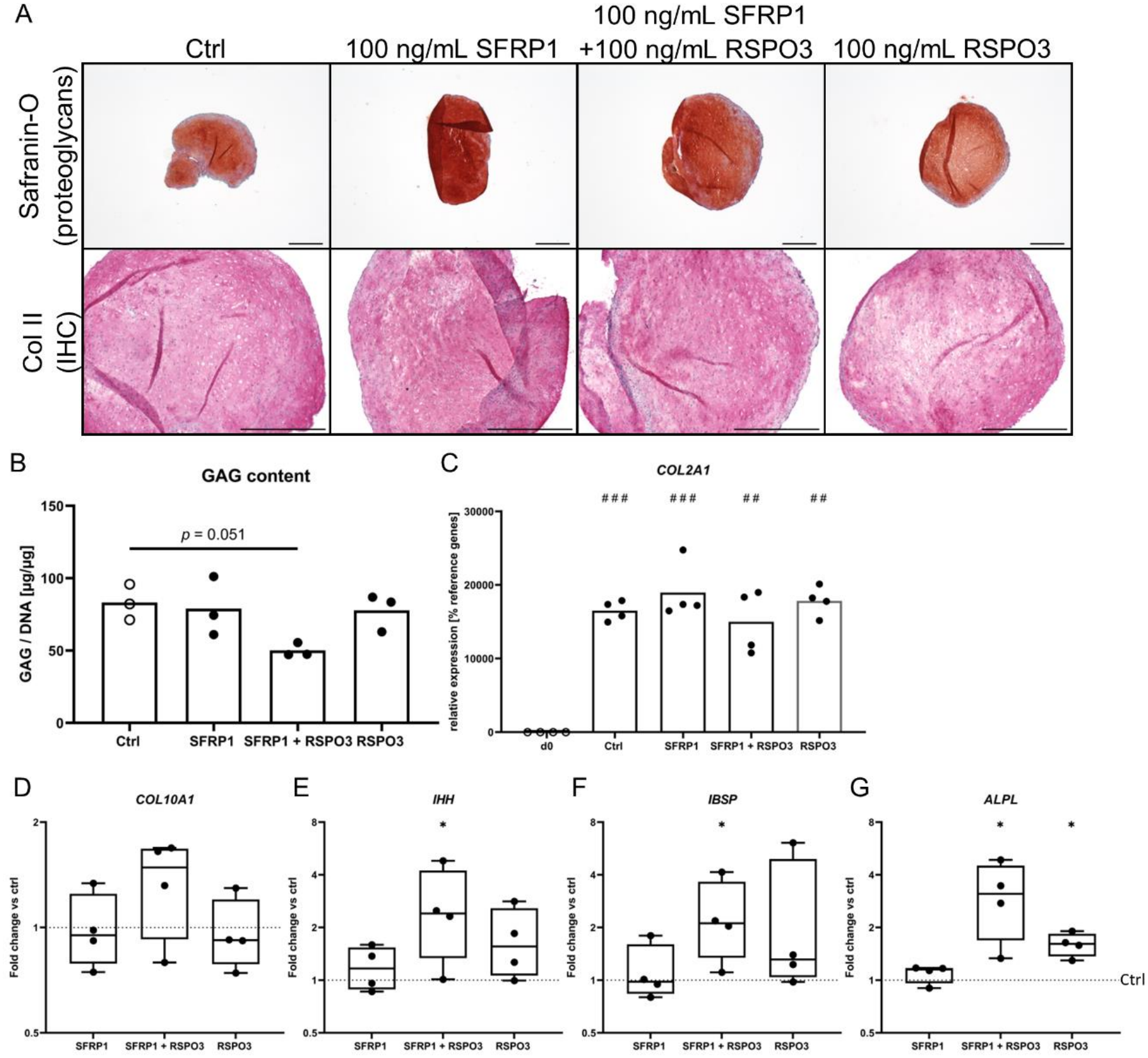
Addition of SFRP1 throughout MSC chondrogenesis does not promote hypertrophic maturation. MSC pellets were cultured in chondrogenic differentiation medium containing TGF-β1 for 35 days with or without addition of SFRP1, RSPO3 or a combination of both throughout the culture period. (A) Histological staining of glycosaminoglycans (GAG) by safranin-O/fast green staining and of type II collagen (Col II) by immunohistochemistry. N = 4. Scale bar: 500 µm. (B) Quantification of GAG content by DMMB assay. GAG content was normalised to DNA content, as measured by PicoGreen assay. N = 3. (C) Gene expression analysis of the chondrocyte marker *COL2A1* by qRT-PCR, using *RPL13* and *CPSF6* as reference genes. N = 6 (SFRP1), 4 (SFRP1+RSPO3, RSPO3). Bars represent mean value, # # indicates p<0.01, # # # indicate p<0.001 vs d0 as determined by paired student’s t-test. Expression of chondrocyte hypertrophy markers (D) *COL10A1*, (E) *IHH* and markers of matrix mineralisation (F) *IBSP*, (G) *ALPL* was assessed by qRT-PCR, normalised to *COL2A1* expression and fold changes calculated relative to the untreated control (dotted line). Box plots represent the interquartile range (25^th^ – 75^th^ percentile), lines within the box the median, and whiskers extend to the maximum and minimum value. * indicate p<0.05 as determined by Mann-Whitney-U testing vs control set to 1.

## DISCUSSION

The application of MSCs for cartilage regeneration requires their differentiation into a stable, articular chondrocyte-like phenotype. Despite considerable progress in the past decades, the underlying mechanisms that direct MSCs towards a hypertrophic phenotype during chondrogenesis still remain insufficiently understood to direct them into a stable articular phenotype. Although the WNT signalling network was determined to contribute to chondrocyte hypertrophy during MSC chondrogenesis, the responsible ligands have not yet been identified, possibly because their levels are simply below the limits of current protein detection. Nevertheless, our previous studies revealed that endogenous WNT ligands are involved in chondrocyte hypertrophy, maturation and subsequent mineralisation (11), and that pro-hypertrophic WNT activity is mediated by canonical WNT/β-catenin signalling (19). Here, we now demonstrate for the first time that RSPO2/3, known to enhance canonical WNT activity in a ligand-dependent manner (28, 38), can enhance chondrocyte maturation and consistently stimulate matrix-mineralising activity during MSC chondrogenesis. Importantly, knockdown of endogenous RSPO2 also reduced ALP activity, and RSPO2/3-mediated stimulation of *ALPL* expression and activity was sensitive to canonical WNT inhibition by DKK1. These data therefore further support the presence of endogenous, canonical WNT ligands during MSC chondrogenesis, although they remain to be identified.

Neither addition of RSPO3 nor RSPO2 resulted in significant anti-chondrogenic effects, even when applied for 35 days of MSC chondrogenesis. These data are consistent with the very minor pro-chondrogenic effects observed upon WNT inhibition (11, 19) as well as the maintained MSC chondrogenesis in the presence of the archetypal canonical WNT ligand WNT3A (19). At earlier stages of MSC chondrogenesis, exogenous RSPO2/3 exhibited broader stimulatory effects on chondrocyte maturation, similar to treatment with WNT3A, and thus consistent with a WNT/β-catenin-mediated acceleration of chondrocyte maturation. In contrast, after 35 days of treatment with RSPO2/3, only *ALPL* expression and ALP activity remained elevated. There are several plausible explanations for this discrepancy: firstly, the levels of endogenous WNT ligands that are enhanced by RSPO2/3 may change during MSC chondrogenesis resulting in distinct effects, and indeed we have previously shown β-catenin to decline during MSC chondrogenesis (11), indicating declining levels of canonical WNT pathway activity and putatively declining efficacy of signal amplification by RSPOs. Secondly, the amplification of endogenous WNT/β-catenin activity during earlier stages of MSC chondrogenesis may drive the expression of feedback inhibitors, including but not limited to WNT11, which we have previously identified as a β-catenin-dependent feedback inhibitor of MSC chondrogenesis, and thirdly, the availability of LGR4/5 (and heparan sulfates) required for the function of RSPO2/3 (39, 40) may change during MSC chondrogenesis. An attenuated efficacy of RSPOs in later stages permits control cells to catch up and reach similar levels of most hypertrophy and osteogenic markers. Altogether, we therefore believe that RSPO2/3 accelerate chondrocyte maturation during MSC chondrogenesis culminating in a sustained increase of matrix mineralising activity.

In addition to modulating WNT activity, RSPO2/3 have also been described to inhibit BMP signalling, whilst RSPO1/4 do not affect BMPs (34). Nevertheless, a recent study also described synergistic effects of RSPO2 and BMP-2 in the context of osteogenic differentiation of MSCs and bone healing (41), suggesting a context-dependent interaction of RSPOs with the BMP signalling network. According to our data, exogenous RSPO2/3 did not alter TGF-β1- or BMP4-induced pSMAD1/5/9 phosphorylation or *ID1* expression during MSC chondrogenesis, and siRNA-mediated knockdown of endogenous RSPO2 did also not affect *ID1* expression. These lacking effects are fully consistent with our previous observation of a strong cross-activation of SMAD1/5/9 by TGF-β1-activated ALK4/5/7 receptors during MSC chondrogenesis, whilst the RSPO2/3 targeted BMP receptor ALK3 showed only little contribution (12). Together, these data strongly indicate that RSPO2/3 do not act as BMP signalling modulators during MSC chondrogenesis. When we included RSPO1 as an additional control to reveal WNT-independent effects of RSPO3, RSPO1 had similar, albeit weaker, effects as WNT3A and RSPO3, thus further demonstrating that RSPO2/3 act primarily via endogenous canonical WNT activity during MSC chondrogenesis.

Similar to RSPO2/3, addition of exogenous SFRP1 did not significantly affect glycosaminoglycan content, type II collagen deposition or expression of *COL2A1*. In contrast to RSPO2/3, SFRP1 alone did not alter chondrocyte hypertrophy and maturation during MSC chondrogenesis apart from a very slight, transient stimulation of *COL10A1* expression, indicating SFRP1 neither consistently amplified nor inhibited endogenous canonical WNT activity. When RSPO3 was applied in combination with SFRP1, no prominent differences were observed between RSPO3 alone and the combined treatment, suggesting that effects observed with combined treatment were mostly due to the presence of RSPO3, but possibly more consistent in the presence of SFRP1. Thus, our data indicate that SFRP1 was not able to antagonise RSPO3 during MSC chondrogenesis, consistent with a previous study that reported SFRP1 was unable to antagonise RSPO2 in cell models of myogenesis (42). The minor effects of SFRP1 on MSC chondrogenesis may seem somewhat surprising, given that *Sfrp1*-deficient mice exhibit a shorter and more calcified hypertrophic zone within the cartilage growth plate (25); however, it is well established that growth factors and signalling molecules from the surrounding perichondrium contribute to skeletal development. Thus, the function of SFRP1 during skeletal development may depend on a factor not present during MSC chondrogenesis. This could also suggest that the direct interaction of SFRP1 and RSPO2/3 that we describe here has a biological relevance in other systems, perhaps during skeletal development, where this factor is indeed present.

Our findings inevitably lead to the question which canonical WNT ligands are amplified by RSPO2/3 during MSC chondrogenesis, a question that we have not addressed within this manuscript. Since RSPO2/3 enhance endogenous WNT activity by increasing the receptor components available for ligand binding, it is of course also possible that several canonical WNT ligands together stimulate chondrocyte hypertrophy and maturation during MSC chondrogenesis, each individually expressed at such a low level that they have so far escaped detection. Still, our data indicate that whilst canonical WNT activity and its amplification by RSPO2/3 regulate chondrocyte maturation, manipulation of RSPO2/3 alone is unlikely to result in the desired lineage-switch of MSC-derived chondrocytes to achieve a stable, articular chondrocyte-like phenotype.

Our study has several limitations. The phenotypic stability of a chondrogenic pellet culture can ultimately only be assessed by in vivo implantation, which we have not performed in this study. Given the very limited effects of RSPO2/3 on chondrocyte maturation markers by d35, we simply do not expect prominent differences in mineralisation and bone formation between untreated and RSPO2/3-treated pellets that warrant animal experiments. Another weakness of our study is the inherent difficulty in the genetic manipulation of human MSCs. Whilst we performed transient, siRNA-knockdown of endogenous RSPO2, chondrocyte maturation markers increase throughout the culture period during MSC chondrogenesis, and it would be interesting to analyse RSPO2-deficient cells at later timepoints. Unfortunately, stable genetic modification often requires several passaging steps and single cell cloning, which typically results in failure of MSCs to undergo chondrogenesis.

## CONCLUSION

Herein, we investigated the contribution of extracellular WNT modulators RSPO2/3 and SFRP1 to chondrocyte hypertrophy and maturation during MSC chondrogenesis. We demonstrate for the first time that RSPO2/3 act as enhancers of endogenous canonical WNT signalling and promote chondrocyte maturation during MSC chondrogenesis to culminate in an increased matrix-mineralising activity. Thus, presence of RSPO2/3 and their ability to amplify canonical WNT activity may be one plausible explanation for the current discrepancy between relevant, endogenous and measurable canonical WNT activity driving chondrocyte hypertrophy during MSC chondrogenesis on the one hand and the continuing failure to detect endogenous canonical WNT proteins on the other hand. We further provide evidence that BMP pathway activity, which is strongly cross-activated by TGF-β during MSC chondrogenesis, is not altered by RSPO2/3, demonstrating that BMP-modulation is neither driving nor compromising the endochondral potency of RSPO2/3. In contrast to RSPO2/3, SFRP1 alone did not affect MSC chondrogenesis and hypertrophic maturation. Together, these insights further illuminate the mechanisms controlling the inevitable hypertrophic differentiation of MSC-derived chondrocytes and contribute to eventually overcoming the current limitations in the translational application of MSCs for cartilage regeneration.

## DECLARATIONS

### Ethics approval and consent to participate

This study was approved by the local ethics committee on human experimentation of the Medical Faculty Heidelberg (S-058/2020) and in agreement with the Helsinki Declaration of 1975 in its latest version. Human bone marrow aspirates were obtained with informed written consent from patients undergoing total hip replacement.

### Consent for publication

Not applicable.

### Availability of data and materials

All data generated during the current study are available from the corresponding author on reasonable request. Previous published transcriptome data (36) (GSE109503, deposited in the Gene Expression Omnibus) were analysed using SkeletalVis (37).

### Authors contributions

HFD – Investigation, Formal analysis, Data curation, Validation, Visualisation, Writing – original draft, Writing – review & editing.

CB – Investigation, Formal analysis, Data curation, Methodology, Validation, Visualisation, Writing – review & editing.

SC – Investigation, Formal analysis, Methodology, Writing – review & editing.

KJ – Investigation, Formal analysis, Writing – review & editing.

VT – Investigation, Formal analysis, Methodology, Validation, Writing – review & editing.

TW – Resources, Writing – review & editing.

CN – Methodology, Conceptualisation, Resources, Writing – review & editing.

SM – Conceptualisation, Methodology, Investigation, Funding acquisition, Project administration, Supervision, Resources, Writing – review & editing.

SD – Conceptualisation, Formal analysis, Funding acquisition, Project administration, Supervision, Resources, Writing – original draft, Writing – review & editing.

## Acknowledgements

The authors would like to thank the patients who donated bone marrow and the surgical team of the Department for Orthopaedics, Heidelberg University Hospital for their assistance in collection. We also thank Nina Hofmann, Julia Meyer and Sarina Losch for excellent technical assistance. For the publication fee we acknowledge financial support by Heidelberg University.

