## Supplemental figures for "RSPO2 and RSPO3 differ from SFRP1 in promoting hypertrophic maturation through canonical WNT signalling during MSC chondrogenesis"

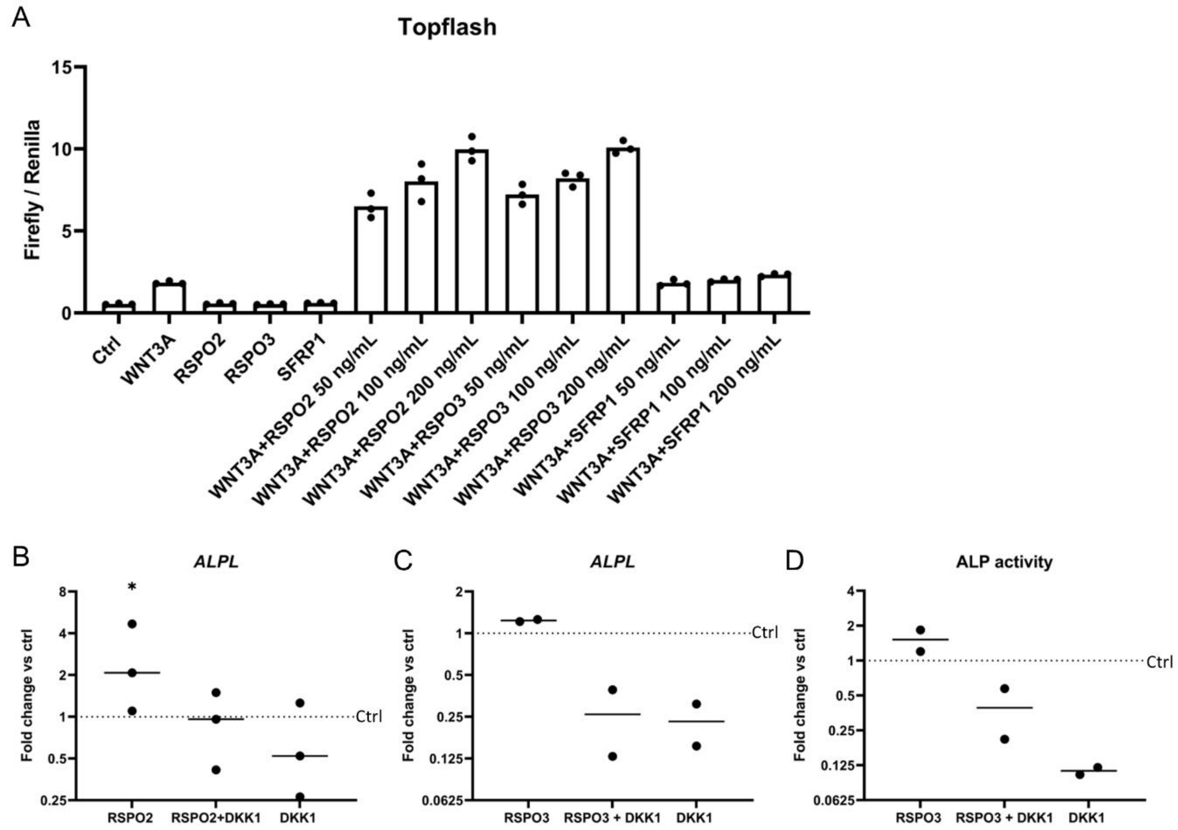


Figure S1 – (A) Topflash reporter assay demonstrates activity of recombinant RSPO2/RSPO3. HEK293T cells were transfected with the topflash reporter construct and renilla luciferase as control as described in the methods section. 24 h after transfection, media were replaced with conditioned media containing WNT3A or recombinant RSPO2, RSPO3, SFRP1 or combinations as indicated. After 48 h of incubation, HEK cells were lysed and luciferase activity recorded as described in the methods section. Bars indicate means, $n = 3$. (B, C) Effect of DKK1 addition on RSPO2/3-mediated *ALPL* stimulation. MSC pellets were cultured in chondrogenic differentiation medium containing TGF-β1 for 35 days with or without addition of 100 ng/mL RSPO3/RSPO2 and/or 200 ng/mL DKK1 throughout the culture period. RNA was isolated and *ALPL* expression assessed by qRT-PCR. Expression was normalised to *COL2A1* and fold changes calculated relative to the untreated control (dotted line). N=3 (RSPO2), 2 (RSPO3). * indicates $p<0.05$ as determined by Mann-Whitney-U testing vs control set to 1. (D) ALP activity on day 35 of chondrogenesis, following addition of RSPO3, DKK1 or co-treatment throughout the culture period. N=2. ALP activity was determined in conditioned media and fold changes calculated relative to the untreated control.

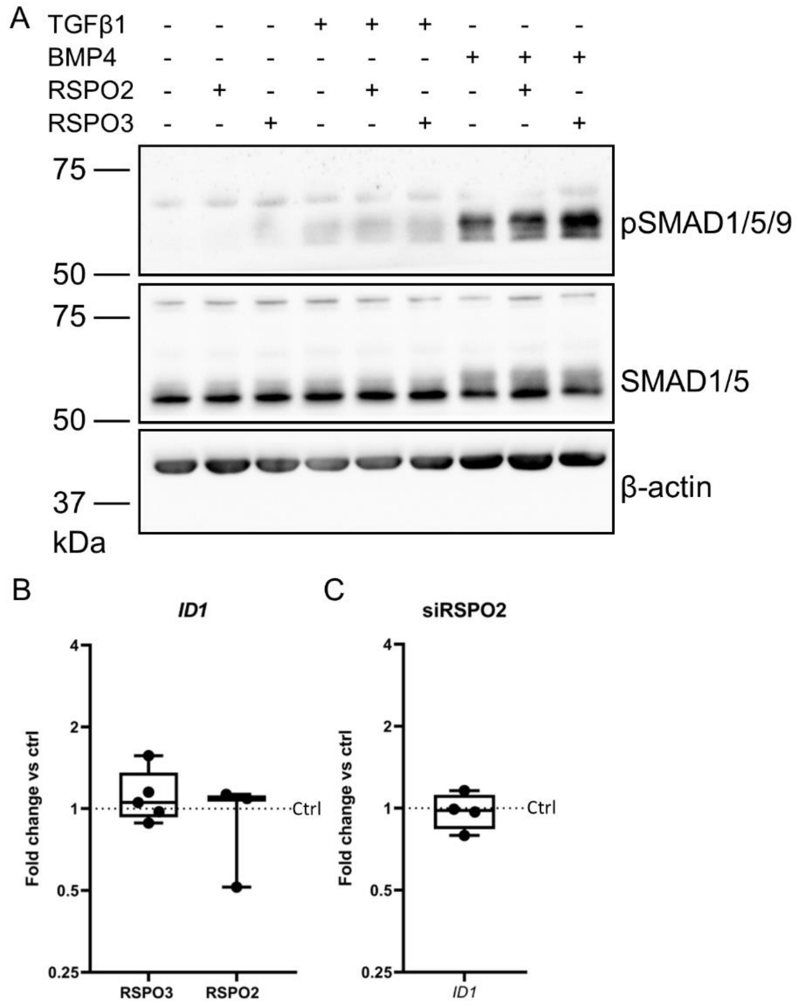


Figure S2 – Addition of RSPO2/3 does not interfere with BMP activity in MSC chondrogenesis. (A) MSCs were subjected to chondrogenic pellet culture in presence or absence of 300 ng/mL RSPO2/3 for a total of 24 h. 1 h before collection, 10 ng/mL TGF-β1 or 10 ng/mL BMP4 were added. Phosphorylation of SMAD1/5/9 was examined by western blotting using total SMAD1/5 and b-actin as loading controls. N = 4. (B) Expression of BMP target gene *ID1* on day 35 of MSC chondrogenesis. MSCs were differentiated into chondrocytes for 35 days in the presence of 10 ng/mL TGF-β1 and 100 ng/mL RSPO2 or RSPO3. *ID1* expression was examined by qRT-PCR using specific primers and *CPSF6* and *RPL13* as reference genes. N = 5 (RSPO3), 3 (RSPO2). (C) *ID1* expression on d14 of MSC chondrogenesis following siRNA-mediated knockdown of endogenous *RSPO2*. *ID1* expression was examined by qRT-PCR using specific primers and *CPSF6* and *RPL13* as reference genes. N = 4. Box plots represent the interquartile range ($25^{th}$ – $75^{th}$ percentile), lines within the box the median, and whiskers extend to the maximum and minimum value.

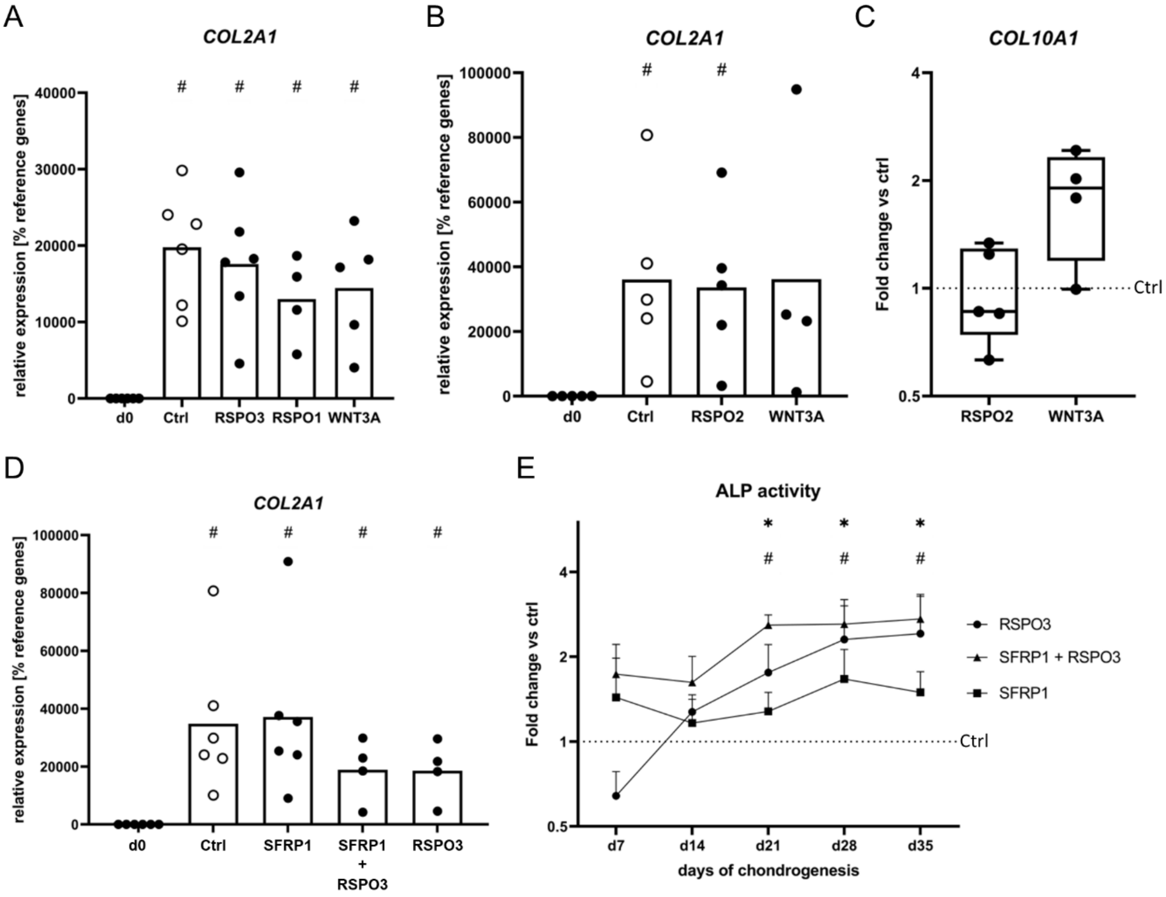


Figure S3 – Rise of *COL2A1* expression from d0 to d18 of MSC chondrogenesis with and without recombinant protein treatments. (A) *COL2A1* expression increased from d0 to d18 in the presence of (A) exogenous RSPO3, RSPO1 or WNT3A, (B) exogenous RSPO2 or WNT3A. *CPSF6* and *RPL13* were used as reference genes. (C) *COL10A1* expression as assessed by qRT-PCR relative to *COL2A1* expression. Box plots represent the interquartile range ($25^{th}$ – $75^{th}$ percentile), lines within the box the median, and whiskers extend to the maximum and minimum value. (D) Rise of *COL2A1* expression from d0 to d18 of MSC chondrogenesis in the presence of SFRP1, SFRP1+RSPO3 or RSPO3. *CPSF6* and *RPL13* were used as reference genes. (A-D) Dots represent independent donors. (A, B, D) Bars represent mean value, # indicates $p<0.05$ vs d0 as determined by paired student’s t-test. (E) Conditioned media from non-treated, SFRP1-treated, SFRP1+RSPO3 or RSPO3-treated pellets were collected at the indicated time points, ALP activity determined and fold changes calculated relative to the untreated control (dotted line). N = 4. Data shown as median -95 %CI, * $p<0.05$ RSPO3 vs ctrl, # indicate $p<0.05$ SFRP1+RSPO3 vs ctrl, respectively, as determined by Mann-Whitney-U testing.

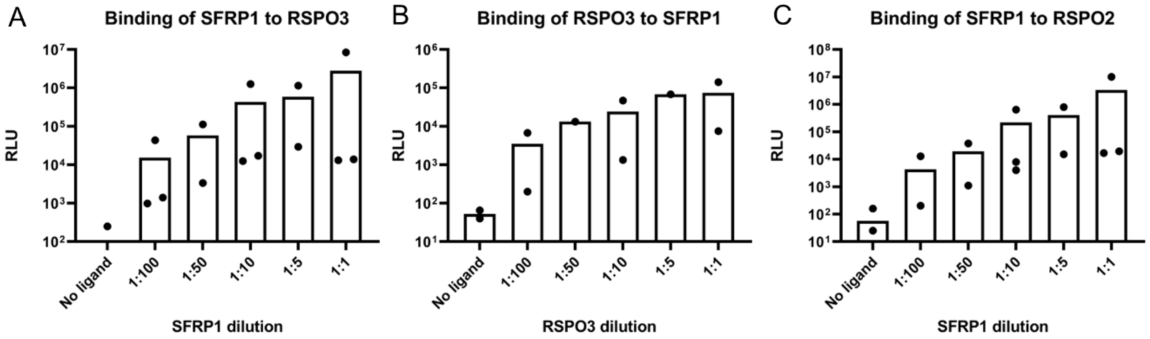


Figure S4 – Solid phase binding assays reveal direct binding of SFRP1 to RSPO3 and RSPO2. Recombinant RSPO3 (A), SFRP1(B) or RSPO2 (C) were coated and incubated with serial dilutions of conditioned media containing (A, C) ALP-tagged SFRP1 or (B) ALP-tagged RSPO3. Bound ligand was detected by recording Firefly luciferase luminescence using AquaSpark™ Alkaline Phosphatase Substrate. N = 1-3 independent experiments.

Supplementary table 1 – Expression of RSPO2, RSPO3 and SFRP1 in GSE109503

| Gene | $Log_2$-fold change d1 vs d0 | $Log_2$-fold change d3 vs d1 | $Log_2$-fold change d7 vs d3 |
| --- | --- | --- | --- |
| *RSPO2* | 1.86 ($p<0.001$) | n.s. | 0.763 ($p<0.01$) |
| *RSPO3* | -2.09 ($p<0.01$) | n.s. | 1.42 ($p<0.05$) |
| *SFRP1* | -1.02 ($p<0.05$) | -1.42 ($p<0.001$) | n.s. |
